# Presynaptic Mu-Opioid Receptors Modulate Medullary Raphe Serotonin Neurons and Contribute to Opioid-induced Respiratory Depression

**DOI:** 10.64898/2026.12.11.773307

**Authors:** Ryan C. Pauly, Keiko Arakawa, Jessica R. Whitaker-Fornek, Erica S. Levitt

## Abstract

Opioid-induced respiratory depression (OIRD) is due to mu-opioid receptor (MOR) activation and can cause fatality in overdose. Medullary raphe serotonin (5-HT) neurons control breathing and other vital autonomic processes that are dysregulated by opioids. Several studies have implicated the medullary raphe in OIRD. Despite this, opioid receptor modulation of medullary raphe 5-HT neurons and their contribution to OIRD remain elusive. We hypothesized that 5-HT neurons are distinctly regulated by opioids along the medullary raphe rostro-caudal axis and that they play a role in OIRD. We found that certain populations of medullary raphe 5-HT neurons express MOR transcript. However, deletion of MORs from 5-HT neurons had no effect on fentanyl-induced respiratory depression measured by whole-body plethysmography. Electrophysiological recordings revealed that most medullary raphe 5-HT neurons were not directly hyperpolarized by opioids. Instead, opioids modulated these neurons predominately through presynaptic MORs expressed on inputs that regulate the release of excitatory and inhibitory neurotransmitters. This presynaptic modulation differed dramatically along the rostro-caudal axis of the medullary raphe. Caudal 5-HT neurons were inhibited via suppression of excitatory inputs, whereas rostral 5-HT neurons were disinhibited due to attenuated inhibitory tone. Conditional deletion of MORs from cells that innervate either the rostral or caudal medullary raphe attenuated fentanyl-induced respiratory rate depression. Thus, OIRD is regulated by presynaptic MORs on inputs to medullary raphe 5-HT neurons, rather than somatodendritic MORs on 5-HT neurons.

**Key Points:**

- Medullary raphe serotonin neurons control breathing and have been implicated in opioid-induced respiratory depression (OIRD) through unknown mechanisms.
- We found that mu-opioid receptors (MORs) in serotonin neurons do not contribute to OIRD, nor does MOR activation directly hyperpolarize most serotonin neurons.
- Medullary raphe serotonin neurons are regulated by presynaptic MORs expressed on inputs onto 5-HT neurons, but the net effect differs by raphe region. Caudal cells are inhibited and rostral cells are disinhibited through presynaptic suppression of glutamate and GABA/glycine release, respectively.
- Deletion of MORs from cells that project to either the rostral or caudal medullary raphe attenuates OIRD.
- Our findings suggest that presynaptic MORs on inputs to serotonin neurons in the medullary raphe contribute to OIRD.

## INTRODUCTION

The widespread availability of potent opioids like fentanyl has led to a public health crisis that claimed the lives of nearly 100,000 Americans in 2022, tripling over the past decade (Hébert & Hill, 2024). Opioids primarily exhibit on-target toxicity by depressing breathing through the mu-opioid receptor (MOR) leading to cardiorespiratory failure and fatality in overdose (Bateman *et al*., 2023). Activation of MORs inhibits neurons in dorsolateral pontine and medullary regions of the brainstem that maintain respiratory rhythm and pattern (Levitt *et al*., 2015; Montandon *et al*., 2016; Bachmutsky *et al*., 2020; Saunders & Levitt, 2020; Varga *et al*., 2020; Baertsch *et al*., 2021; Liu *et al*., 2021). While considerable advancements have been made in understanding where opioids act in the brainstem respiratory network, mechanisms of opioid-induced respiratory depression (OIRD) remain unclear.

Serotonin (5-HT) plays a key role in regulating breathing, albeit its regulation of breathing may depend on the population of serotonergic nuclei in question (Hodges & Richerson, 2010). The raphe is the primary source of 5-HT in the brain and is comprised of multiple subregions along the midline of the medulla, pons, and midbrain. The medullary raphe is comprised of three predominate regions; the raphe obscurus (ROb), raphe pallidus (RPa) and raphe magnus (RMg) that each demonstrate distinct roles in regulating vital autonomic processes and breathing (Hornung, 2003). Mice lacking serotonin neurons have impaired breathing (Hodges *et al*., 2008; Hodges *et al*., 2009). Activation of 5-HT neurons specifically in the ROb, the caudal-most raphe region, stimulates breathing in anesthetized animals (Depuy *et al*., 2011). In contrast, stimulation of the RMg, located more rostrally, slows breathing and causes apnea, but it is unknown if this is mediated by 5-HT neurons (Aoki & Nakazono, 1992; Verner *et al*., 2004; Cao *et al*., 2006).

MORs are distributed throughout medullary raphe subregions in rodents, but 5-HT neuron specific expression is unclear (Pan *et al*., 1990; Phillips *et al*., 2012; Furdui *et al*., 2024). Microinjection of MOR agonist into caudal (approximately ROb) portions of the medullary raphe reduced respiratory output and chemoreflexes in anesthetized rats (Zhang *et al*., 2007, 2009). Furthermore, microinjection of naloxone, an opioid receptor antagonist, into the caudal medullary raphe (approximately ROb) attenuated opioid-induced respiratory depression (OIRD) in adult ventilated, vagotomized, decerebrate rabbits (Palkovic *et al*., 2022). The RMg may also have a role in OIRD since microinjection of MOR agonist into the rostral ventromedial medulla (approximately overlapping RMg) reduced respiratory rate in lightly anesthetized rats (Phillips *et al*., 2012). Importantly, these microinjection studies do not distinguish between the contributions of distinct cell types and pre- vs post-synaptic opioid receptors to OIRD. The MOR-dependent actions of opioids in the medullary raphe observed in these studies could primarily result from non-serotonergic cells or inputs with presynaptic MORs. The distinct contributions of postsynaptic and presynaptic opioid receptors to 5-HT neuron activity along the rostro-caudal axis of the medullary raphe and their role in OIRD remains a significant knowledge gap. Herein we evaluated MOR expression in 5-HT neurons across the rostro-caudal axis, the functional significance of MORs on 5-HT neurons and on inputs to the medullary raphe to OIRD and determined how opioids influence medullary raphe 5-HT neurons at a cellular level.

## RESULTS

### Mu-opioid receptors are differentially expressed in 5-HT neurons along the rostro-caudal axis of the raphe

Prior work in rodents has shown that certain populations of 5-HT neurons express MOR (Kalyuzhny *et al*., 1996; Okaty *et al*., 2015; Okaty *et al*., 2020; Castro *et al*., 2021). To examine MOR expression in 5-HT neurons across the rostral-caudal axis of the medullary raphe, we first crossed *Oprm1*-Cre mice with Ai14 tdTomato Cre-reporter mice to generate *Oprm1*-Cre/Ai14 mice that express tdTomato (tdT) in cells that expressed *Oprm1* at any point during development. *Oprm1* is the gene encoding for MOR. We then immunolabeled brain slices from *Oprm1*-Cre/Ai14 mice for tryptophan hydroxylase 2 (Tph2), the rate limiting enzyme for the synthesis of 5-HT, to determine the proportion of 5-HT neurons that are tdT-labeled as a proxy for cells with a history of *Oprm1* expression (Figure 1A). The proportion of Tph2 positive cells with a history of *Oprm1* expression (Figure 1C, R^2^ = 0.575, *p* < 0.0001) and total count (Figure 1D, R^2^ = 0.441, *p* < 0.0001) were positively correlated with distance from bregma. Therefore, a greater proportion of caudal raphe 5-HT neurons had a history of *Oprm1* expression than rostral raphe 5-HT neurons. The lateral paragigantocellular region (LPGi), an extra-raphe cell group that contains 5-HT neurons, also possessed robust colocalization of tdT and Tph2 in caudal areas contributing to this correlation. We also observed tdT in a small population of 5-HT neurons in the caudal DR just ventral to the aqueduct that corresponds to the cluster 12 cell group (Okaty *et al*., 2020), resulting in the slight uptick in co-expression in some of the slices from the caudal DR shown in Figure 1C and D. Because this cluster is a small population of cells, the magnitude of effect is masked by the other 5-HT neurons located in the slice at that coordinate that do not express tdT.

**Figure 1.**
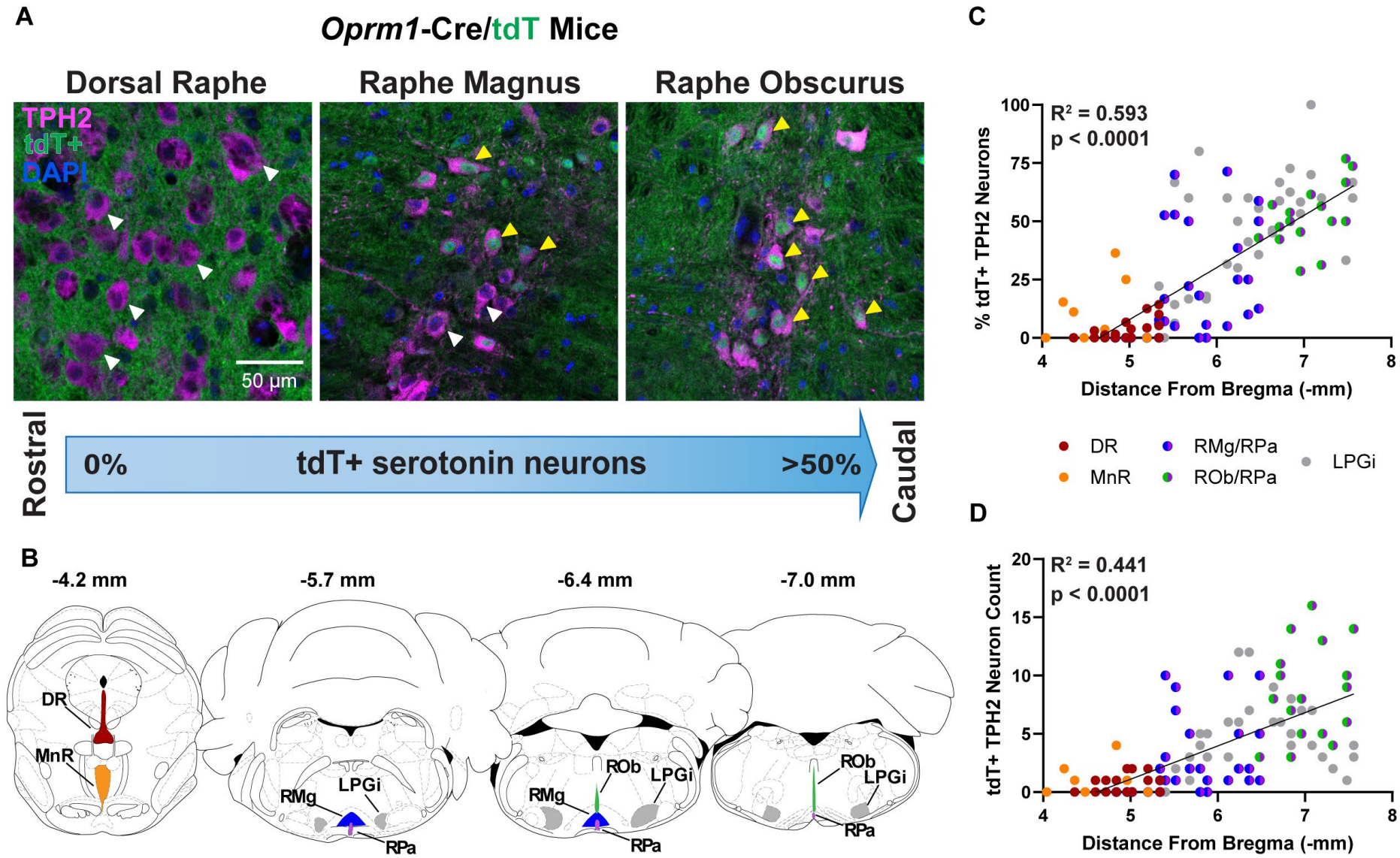
5-HT neurons along the rostro-caudal axis with a history of MOR expression. (A) Representative images of 5-HT neurons immunolabeled for TPH2 (magenta) that expressed MOR at any point in development (yellow arrowheads) or lack MOR (white arrowheads) indicated by tdTomato (tdT) reporter expression (green). (B) Coronal sections from the mouse brain atlas color coded for 5-HT neuron containing nuclei analyzed, with the corresponding distance from bregma above. Abbreviations include Dorsal Raphe (DR), Median Raphe (MnR), Raphe Magnus (RMg), Raphe Pallidus (RPa), Raphe Obscurus (ROb), and Lateral Paragigantocellular (LPGi). (C) The percentage of 5-HT neurons and (D) total 5-HT cell count that expressed MOR is positively correlated with distance from bregma. Each point denotes an image from its respective color-coded region (n=3 mice). Cell counts were combined for the RMg/RPa (blue/purple) and ROb/RPa (green/purple) when each pair of regions was present in the same slice.

### Mu-opioid receptors in 5-HT neurons do not contribute to opioid-induced respiratory depression

Since prior studies have implicated the medullary raphe in OIRD (Zhang *et al*., 2007, 2009; Palkovic *et al*., 2022), we next sought to evaluate the specific contribution of MORs on 5-HT neurons to OIRD. We hypothesized that MORs on 5-HT neurons contribute to OIRD and that deletion of MORs from 5-HT neurons would attenuate OIRD. To test this hypothesis, we crossed mice expressing Cre recombinase under control of ePet with MOR^fl/fl^ mice to generate ePet-Cre/MOR^fl/fl^ mice that lack MORs in *Pet-1*-expressing 5-HT neurons. ePet, the enhancer region of Pet-1, is a transcription factor selectively expressed in 5-HT neurons that regulates the maturation and differentiation of 5-HT neurons (Hendricks *et al*., 1999). To verify deletion of *Oprm1* in 5-HT neurons we conducted fluorescent in situ hybridization with riboprobes for *Oprm1* and *Tph2* transcript (Figure 2). Medullary raphe cell counts were grouped as either rostral (RMg and RPa -5.3 to -6.4 mm) or caudal (ROb and RPa -6.4 to -7.4 mm) depending on their anteroposterior coordinate with respect to bregma. We identified *Oprm1* transcript co-expressed with 38.2% of *Tph2*-expressing cells in the rostral medullary raphe (Figure 2A and B) and 30.4% in the LPGi of control MOR^fl/fl^ mice (Figure 2C and D), consistent with the genetic labeling approach described above (Figure 1). Representative images with quantification demonstrate that the percentage of *Tph2*-expressing cells co-expressing *Oprm1* is reduced in the rostral medullary raphe (Figure 2A and B, *p =* 0.0097) and LPGi (Figure 2C and D, *p* = 0.0040) of ePet-Cre/MOR^fl/fl^ mice (10.8% and 12.6%, respectively) compared to MOR^flfl^ mice (38.2% and 30.4%, respectively). In stark contrast to the genetic labeling approach that indicates a history of *Oprm1* expression, we observed limited *Oprm1* expression in caudal medullary raphe 5-HT neurons in both genotypes (ePet-Cre/MOR^fl/fl^ 6.7%, MOR^fl/fl^ 4.0%, Figure 2E and F), with no significant genotype difference. This adulthood expression pattern is consistent with RNA-sequencing of 5-HT neurons (Okaty *et al*., 2015). Together, these results suggest that *Oprm1* transcript is present in a portion of RMg/RPa and LPGi 5-HT neurons in adult mice, which is significantly reduced in ePet-Cre/MOR^fl/fl^ mice.

**Figure 2.**
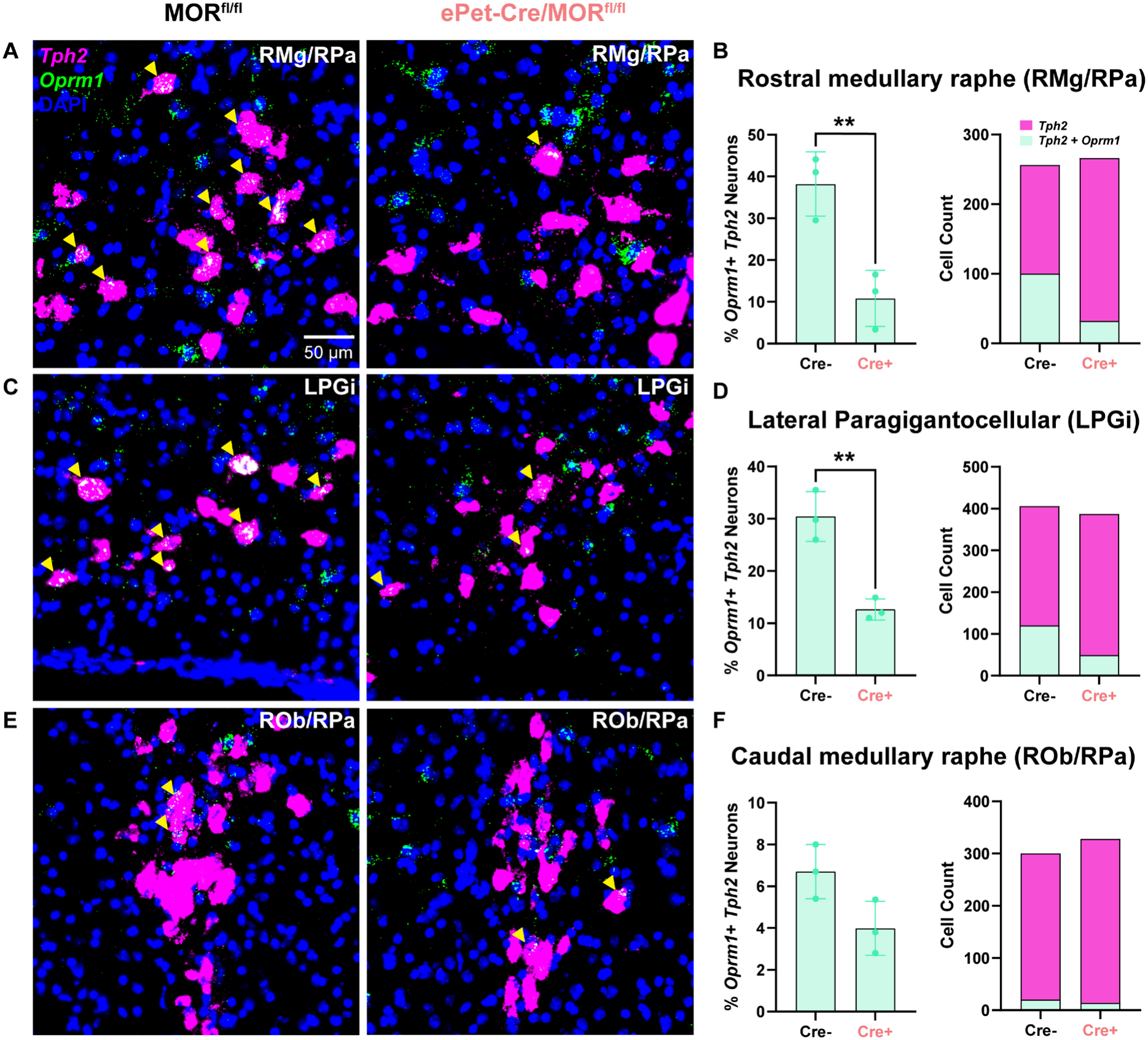
Deletion of *Oprm1* in 5-HT neurons of ePet-Cre/MOR^fl/fl^ mice. **(A)** Representative fluorescent in situ hybridization images display the rostral medullary raphe (RMg/Rpa), **(C)** lateral paragigantocellular (LPGi) and **(E)** caudal medullary raphe (ROb/RPa) with riboprobes targeting *Oprm1* (green) and *Tph2* (magenta) transcript in MOR^fl/fl^ (left) and ePet-Cre/MOR^fl/fl^ (right) mice. Yellow arrowheads denote examples of 5-HT neurons positive for *Oprm1* transcript. The percentage of 5-HT neurons co-expressing *Oprm1* was reduced in ePet-Cre/MOR^fl/fl^ (Cre+) mice compared to MOR^fl/fl^ (Cre-) mice in the **(B)** rostral medullary raphe (unpaired *t*-test, *t* (4) = 4.648, *p* = 0.0097) and **(D)** LPGi (unpaired *t*-test, *t* (4) = 5.939, *p* =0.0040), but not the **(F)** caudal medullary raphe (unpaired *t*-test, *t* (4) = 2.566, *p* = 0.0622), For percentages, bars depict the mean ± SD, n=3 mice per genotype. Total neuron counts of *Oprm1-*expressing (light green) and lacking (magenta) 5-HT neurons are disaplyed rightmost. Counts were derived from 4-6 sections spanning across slices containing the medullary raphe per mouse. ** *p* < 0.01.

We measured breathing in freely moving ePet-Cre/MOR^fl/fl^ mice and Cre-negative MOR^fl/fl^ littermate control mice using whole-body plethysmography in room air and under 5% CO_2_ following an injection of saline or three different doses of fentanyl (0.3, 1.0, and 3.0 mg/kg, i.p.) utilizing a within-subject design (Figure 3). Elevated CO_2_ (5%) was used to evaluate the hypercapnic ventilatory response, which involves 5-HT neurons (Hodges *et al*., 2008; Brust *et al*., 2014; Hennessy *et al*., 2017; Wu *et al*., 2026), is blunted by opioids (Bailey *et al*., 1990; Dahan *et al*., 2001; Maletz *et al*., 2022) and is a sensitive measure of OIRD. Fentanyl reduced respiratory frequency and peak inspiratory flow (PIF) in room air and 5% CO_2_ relative to saline (Figure 3A-E). Surprisingly, there were no genotype differences in respiratory frequency and PIF (Figure 3B-E), at any fentanyl dose. The culmination of these data suggests that contrary to our hypothesis, MORs on 5-HT neurons do not regulate OIRD in any substantial capacity in mice.

**Figure 3.**
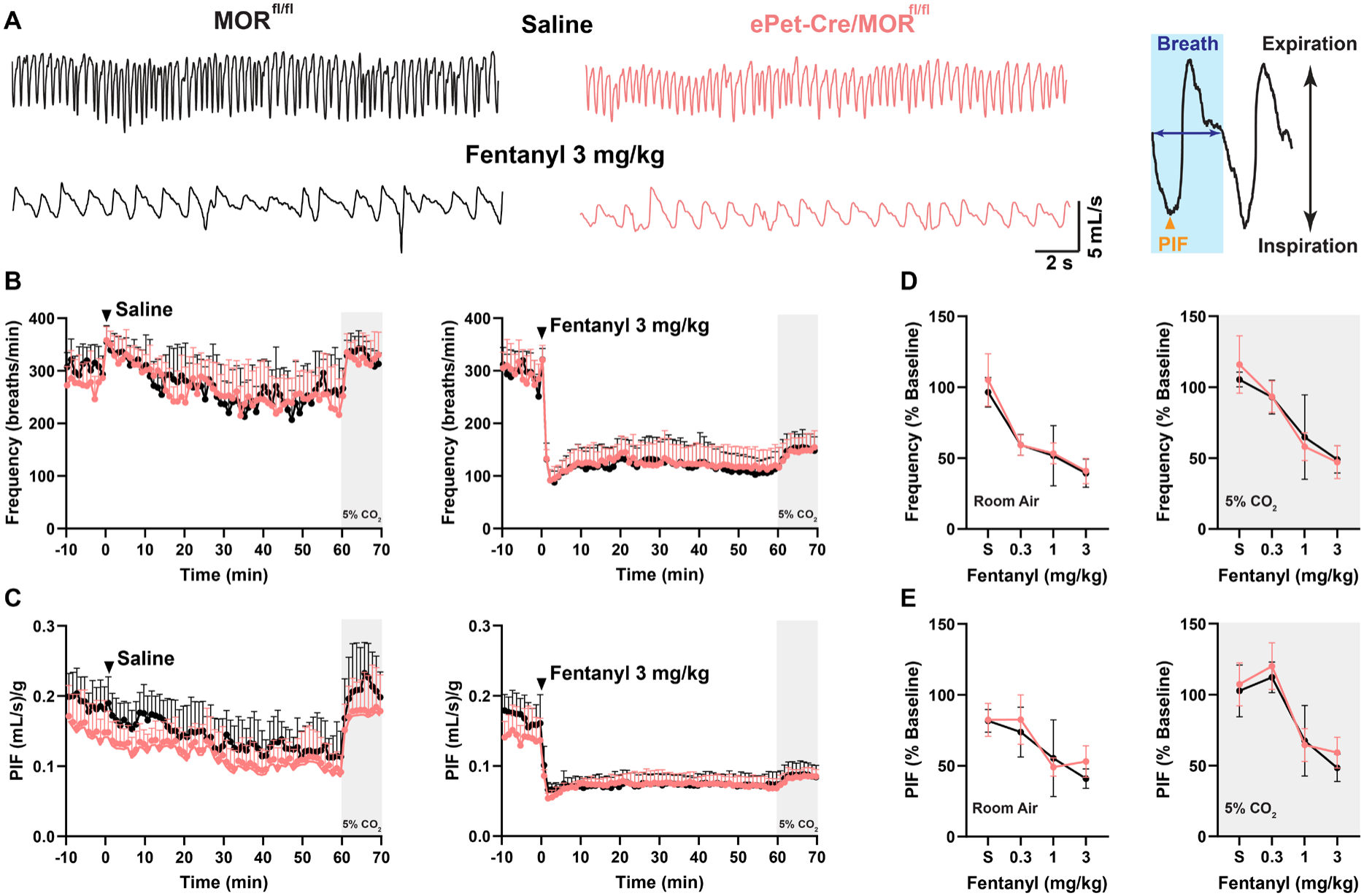
Mu-opioid receptors in 5-HT neurons do not contribute to fentanyl-induced respiratory depression. **(A)** Representative whole-body plethysmography traces from ePet-Cre/MOR^fl/fl^ and MOR^fl/fl^ mice following an injection of saline or fentanyl (3 mg/kg, i.p.). **(B)** Breathing frequency and **(C)** peak inspiratory flow (PIF) at baseline and following injection of saline or fentanyl (3mg/kg, i.p.) (black triangle, t=0) plotted acorss time in room air and in 5% CO_2_ (shaded region). **(D)** Mean breathing frequency and **(E)** PIF as a percentage of baseline (t=-10 to 0) 5-20 minutes after injection of saline or fentanyl (0.3, 1, 3 mg/kg, i.p.) in room air or 5% CO_2_ (shaded graph). Fentanyl dose dependently decreased breathing rate (repeated measures two-way ANOVA, *F* (3,36) = 67.91, *p* < 0.0001) and PIF (repeated measures two-way ANOVA, *F* (3,36) = 26.35, *p* < 0.0001) with no differences detected between genotypes at any fentanyl dose. n=7 mice per genotype (3 males and 4 females) utilzing a within-subject experimental design. All data points are depicted as the mean ± SD, * *p* < 0.05.

### Medullary raphe 5-HT neurons are not hyperpolarized by opioids

We next sought to characterize the opioid sensitivity of medullary raphe 5-HT neurons along the rostro-caudal axis at the cellular level. Somatodendritic MORs directly hyperpolarize neurons by activating G protein-coupled inwardly rectifying potassium channels (GIRK). Given that *Oprm1* transcript was present in some medullary raphe 5-HT neurons in adulthood (Figure 2), we hypothesized that a portion of medullary raphe 5-HT neurons would be hyperpolarized by MOR activation. To test this hypothesis, we crossed ePet-Cre mice with tdTomato Cre-reporter -Ai14 mice to genetically label 5-HT neurons with tdT (Figure 4A). We then made whole-cell voltage-clamp recordings from tdT-labeled medullary raphe 5-HT neurons contained in brain slices (Figure 4). We focused specifically on the medullary raphe (RMg, RPa, and ROb) because these nuclei have an established role in breathing control (Aoki & Nakazono, 1992; Verner *et al*., 2004; Cao *et al*., 2006; Hodges & Richerson, 2010; Depuy *et al*., 2011) and OIRD (Zhang *et al*., 2007, 2009; Phillips *et al*., 2012; Palkovic *et al*., 2022) with direct innervation of respiratory motor nuclei and respiratory rhythm generating centers (Brust *et al*., 2014; Hennessy *et al*., 2017). 5-HT neurons express 5-HT1A autoreceptors that activate GIRK channels to hyperpolarize the cell and reduce 5-HT release (Sharp & Hjorth, 1990; Pan *et al*., 1993). Given this, we pharmacologically verified the serotonergic nature and capability of GIRK-mediated hyperpolarization of tdT-labeled cells in a subset of recordings. Application of the 5-HT1A agonist 8-OH-DPAT (1 μM) produced an outward current in the vast majority of tdT-labeled neurons (37 of 43) (Figure 4B). This current was blocked by the 5-HT1A antagonist WAY (3 μM) and reversed at the potassium equilibrium potential (Figure 4B), consistent with activation of GIRK conductance.

**Figure 4.**
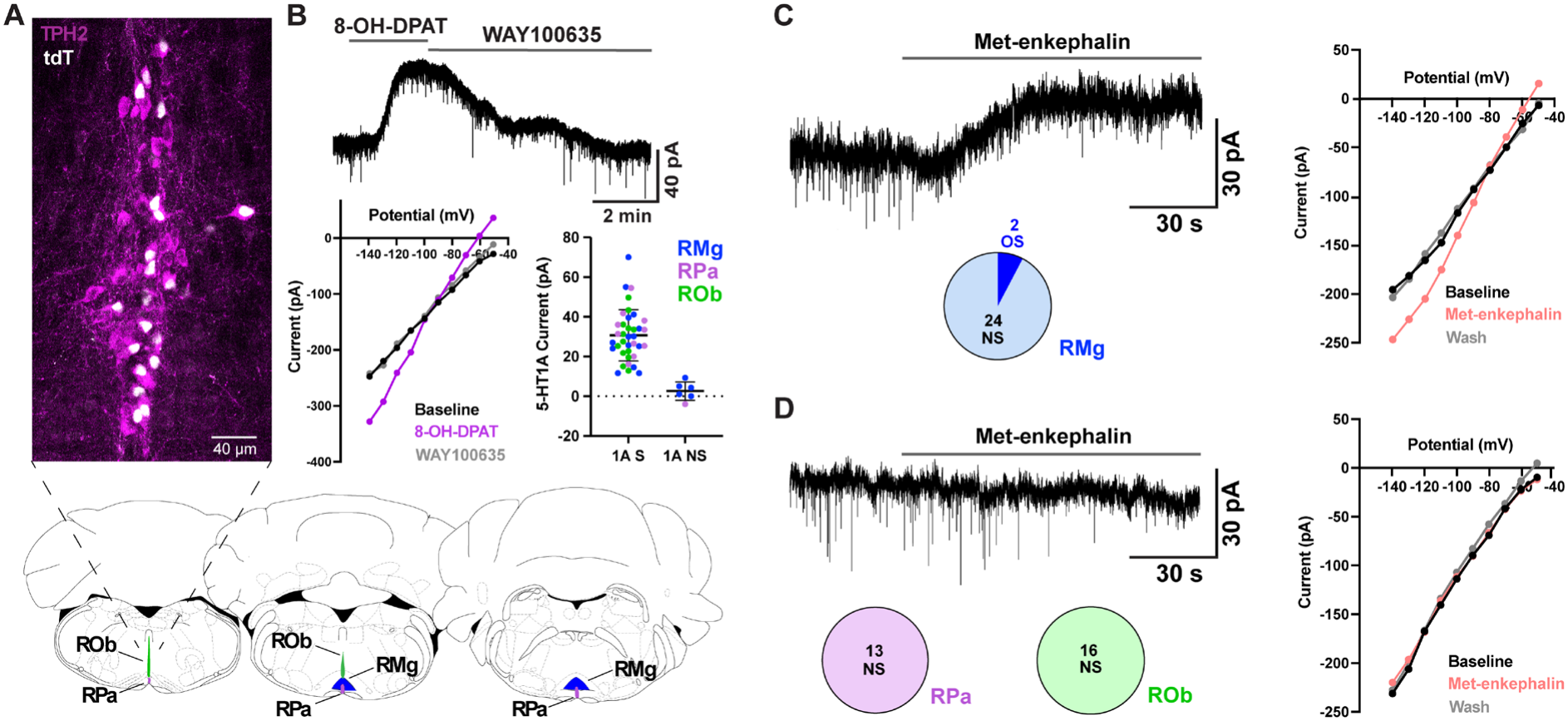
Most medullary raphe 5-HT neurons are not hyperpolarized by opioid receptor activation. **(A)** Histological verification of tdTomato (tdT, white) expression in 5-HT neurons immunolabeled for TPH2 (magenta) in ePet-Cre/Ai14 mice. The representative image displays a coronal section of the raphe obscurus (ROb). **(B)** Pharmacological verification that tdT containing cells are serotonergic and hyperpolarized by 5HT1A-mediated GIRK activation. The representative whole-cell voltage-clamp recording demonstrates that the 5HT1A agonist 8-OH-DPAT (1 µM) generated an outward current that was reversed by the 5HT1A antagonist WAY100635 (3 µM). This hyperpolarizing current reversed near the equilibrium potential of potassium (-91 mV). 8-OH-DPAT hyperpolarized (1A S) 37/43 tdT-labeled cells Summary graph inset, each point is an individual recording that is color coded for its respective medullary raphe region. Line and error are mean ± SD. **(C)** Whole-cell voltage-clamp recording from a tdT-labeled raphe magnus (RMg) cell that is opioid sensitive (OS) and hyperpolarized by met-enkephalin through an increase in potassium conductance that reversed near the equilibrium potential of potassium (right). Two RMg cells were OS while twenty-four were not sensitive (NS). **(D)** Whole-cell voltage-clamp recording from a tdT-labeled medullary raphe cell that is NS. Not a single raphe pallidus (RPa, n=13, 10 rostral and 3 caudal) or raphe obscurus cell (ROb, n=16) was hyperpolarized by met-enkephalin.

To determine the opioid sensitivity of medullary raphe 5-HT neurons, we applied the endogenous opioid agonist met-enkephalin (3 μM). This concentration was chosen because of its robust ability to activate MOR-mediated hyperpolarization of dorsolateral pontine neurons and respiratory rhythm generating neurons in the medulla while remaining rapidly reversible without the use of an opioid receptor antagonist (Levitt *et al*., 2015; Levitt & Williams, 2018; Varga *et al*., 2020; Bateman & Levitt, 2023). Surprisingly, only 2 of 55 cells across the medullary raphe exhibited an outward hyperpolarizing current in response to the endogenous opioid agonist met-enkephalin (3 μM, Figure 4C and D). In these 2 cells, hyperpolarization via canonical GIRK activation was verified through increased conductance that reversed near the equilibrium potential of potassium (-91 mV) in current-voltage relationship plots (Figure 4C). The two cells that were hyperpolarized by met-enkephalin were also hyperpolarized by 8-OH-DPAT and were found in the RMg at rostral coordinates (-5.3 and -5.5 mm from bregma). Not a single RPa (n = 13, 10 rostral and 3 caudal) or ROb (n = 16) cell was hyperpolarized by met-enkephalin (Figure 4C). These data suggest that despite a portion of 5-HT neurons expressing *Oprm1* transcript, which was most notable in the rostral medullary raphe (38.2%, Figure 2A and B), the vast majority of medullary raphe 5-HT neurons we recorded from do not possess MOR that is functionally capable of inducing hyperpolarization via a canonical GIRK mechanism.

### 5-HT neurons receive distinct excitatory vs. inhibitory synaptic inputs

Prior studies that have implicated MORs in the medullary raphe in OIRD utilized MOR agonist microinjections into the medullary raphe which does not distinguish between the contributions of pre- and postsynaptic MORs (Zhang *et al*., 2007, 2009; Palkovic *et al*., 2022). The absence of outward currents evoked by met-enkephalin prompted us to characterize the nature (i.e. excitatory vs inhibitory) and opioid sensitivity of inputs onto medullary raphe 5-HT neurons to determine if there are presynaptic actions of opioids along the rostro-caudal axis. We made whole-cell voltage-clamp recordings from tdT-labeled medullary raphe 5-HT neurons contained in brain slices from ePet-Cre/Ai14 mice. Following a baseline period, the AMPA receptor antagonist DNQX (10 μM), or the GABA_A_ and glycine receptor antagonist picrotoxin (100 μM) were used to isolate inhibitory or excitatory neurotransmission, respectively (Figure 4). NMDA receptors were blocked by MK-801 preincubation in all conditions.

Pharmacological isolation revealed that GABA/glycine accounted for approximately half of the spontaneous neurotransmission in rostral medullary raphe cells (RMg and RPa -5.3 to -6.4 mm) (sIPSC frequency was 53% ± 5.4 of the baseline sPSC frequency, Figure 5A and B). Conversely, caudal medullary raphe cells (ROb and RPa -6.4 to -7.4 mm) exhibited a sIPSC frequency that was significantly lower at 14% ± 8.4 of the baseline sPSC frequency (*p* < 0.0001, Figure 5A and B). These data plotted as a function of distance from bregma revealed a significant negative correlation between distance from bregma and sIPSC frequency (R^2^ = 0.47, *p* = 0.0001, Figure 5C). This indicates that caudal medullary raphe 5-HT neurons receive starkly limited inhibitory inputs relative to rostral medullary raphe 5-HT neurons, and that inhibitory neurotransmission onto 5-HT neurons progressively decreases at increasingly caudal coordinates in the medullary raphe.

**Figure 5.**
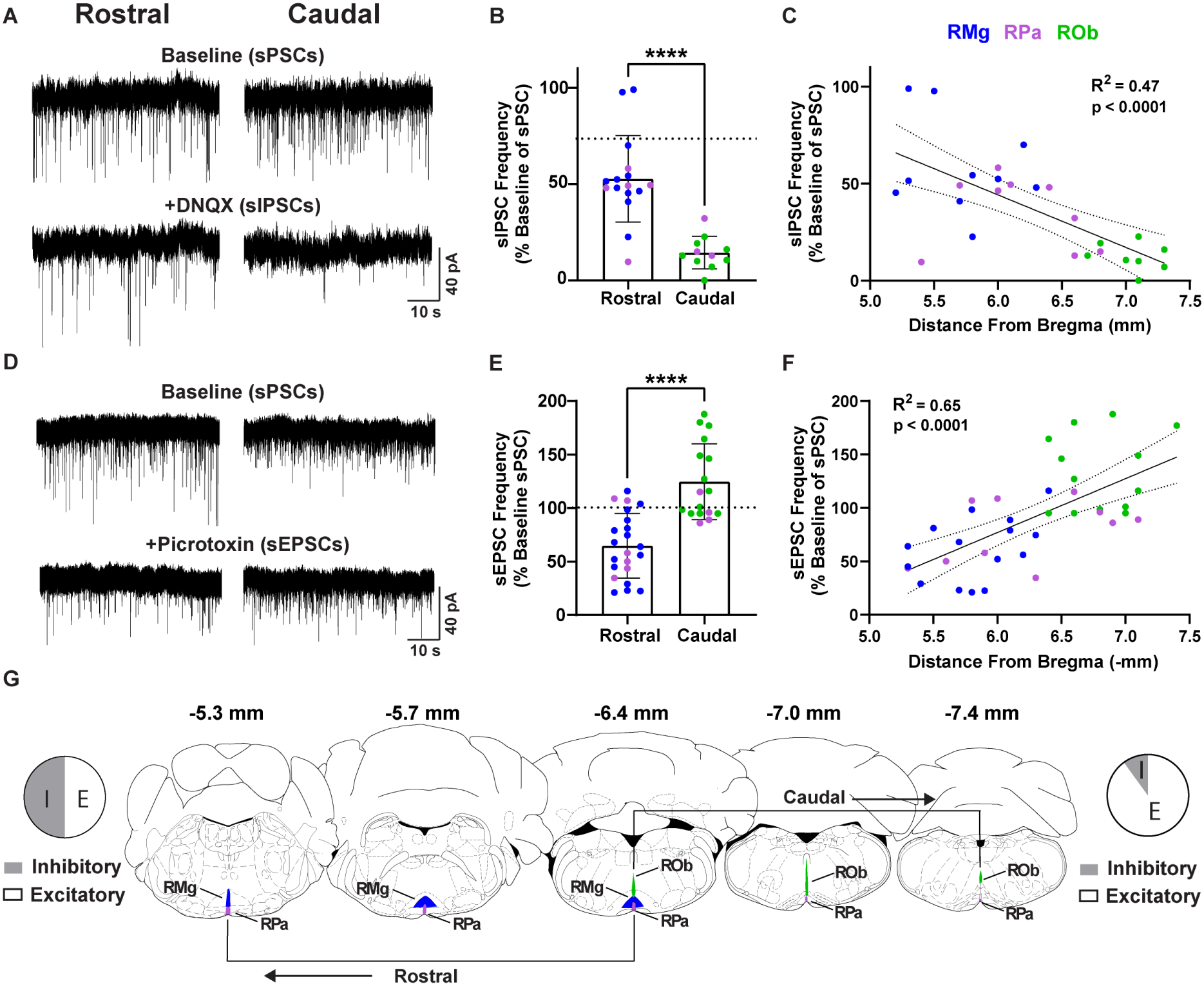
Medullary raphe 5-HT neurons receive distinct excitatory vs. inhibitory synaptic inputs. **(A)** Whole-cell voltage-clamp recordings from rostral and caudal medullary raphe tdT-labeled cells of ePet-Cre/Ai14 mice at baseline and in DNQX. **(B)** As a percentage of baseline spontaneous post synaptic current (sPSC) frequency, pharmacologically isolated spontaneous inhibitory postsynaptic current (sIPSC) frequency is lower in caudal (n=10 cells) compared to rostral (n=17 cells) medullary raphe cells (unpaired *t*-test, *t* (26) = 5.582, *p* < 0.0001). **(C)** sIPSC frequency as a percentage of sPSC frequency at baseline is negatively correlated with distance from bregma. **(D)** Whole-cell voltage-clamp recordings from rostral and caudal medullary raphe tdT-labeled cells at baseline and in picrotoxin. **(E)** As a percentage of baseline spontaneous post synaptic current (sPSC) frequency, pharmacologically isolated spontaneous excitatory postsynaptic current (sEPSC) frequency is greater in caudal (n=17 cells) compared to rostral (n=21 cells) medullary raphe cells (unpaired *t*-test, *t* (37) = 5.695, *p* < 0.0001). **(F)** sEPSC frequency as a percentage of sPSC frequency at baseline is positively correlated with distance from bregma. Each point is an independent recording. Bars depict the mean ± SD. **(G)** Schematic displaying coronal sections of the medullary raphe with distance from bregma displayed above. Regions of the medullary raphe are color coded, and brackets demonstrate the classification of rostral vs caudal medullary raphe nuclei. Pie charts represent approximate excitatory vs inhibitory neurotransmission balance in rostral (left) vs caudal (right) medullary raphe 5-HT neurons. Further abbreviations include, raphe obscurus (ROb), raphe magnus (RMg), and raphe pallidus (RPa). **** *p* < 0.0001.

To further validate this finding, we performed the reverse experiment where picrotoxin was added to pharmacologically isolate excitatory transmission. Rostral medullary raphe 5-HT cells exhibited a sEPSC frequency that was 64% ± 6.4 of the baseline sPSC frequency. Interestingly, caudal medullary raphe 5-HT cells exhibited a sEPSC frequency that was significantly greater at 124 % ± 8.6 of the baseline sPSC frequency (*p* < 0.0001, Figure 5D and E). Thus, picrotoxin had little effect in decreasing sPSC frequency among caudal medullary raphe 5-HT cells, with some ROb cells even showing an increase in sPSC frequency. The increase in sEPSC frequency above baseline is likely due to disinhibition of excitatory synapses on ROb 5-HT neurons. These data plotted as a function of distance from bregma revealed a significant positive correlation between distance from bregma and sEPSC frequency (R^2^ = 0.65, *p* < 0.0001, Figure 5F). This correlation persists even with only RMg and RPa cells after excluding ROb cells which may skew the correlation due to disinhibition, (R^2^ = 0.24, *p* = 0.0132). Thus, the proportion of excitatory neurotransmission onto 5-HT neurons progressively increases at increasingly caudal coordinates in the medullary raphe. With the linear correlation plots in DNQX (Figure 5C) and picrotoxin (Figure 5F) resulting in opposing correlations, these data indicate that excitatory vs inhibitory inputs onto 5-HT neurons in medullary raphe subregions are a function of distance from bregma rather than merely medullary raphe subregion (RMg, RPa, or ROb). Whereby, caudal medullary raphe 5-HT neurons receive primarily excitatory neurotransmission with starkly limited inhibitory tone. Conversely, rostral medullary raphe 5-HT neurons, on average, exhibit an equal balance of excitatory and inhibitory neurotransmission (Figure 5G).

### Presynaptic opioid receptors attenuate neurotransmitter release onto 5-HT neurons

Since met-enkephalin did not hyperpolarize a single caudal medullary raphe 5-HT neuron (Figure 4) and microinjection of MOR agonist into the caudal medullary raphe depressed breathing (Zhang *et al*., 2007, 2009), we hypothesized that medullary raphe 5-HT neurons are primarily regulated by presynaptic opioid receptors on inputs onto raphe neurons. To test this hypothesis, we made whole-cell voltage-clamp recordings from tdT-labeled medullary raphe neurons and applied met-enkephalin (3 μM) following pharmacological isolation of sEPSCs or sIPSCs. Met-enkephalin significantly reduced sEPSC frequency (*p* = 0.0002) in caudal medullary raphe cells which was reversed when met-enkephalin was washed from the slice (*p* = 0.0043, Figure 6C). Met-enkephalin did not significantly reduce sEPSC frequency in rostral medullary raphe cells (*p* = 0.0921), despite a significant increase in sEPSC frequency during wash compared to met-enkephalin (*p* = 0.0286, Figure 6A). This discrepancy is likely due to heterogenous responses to met-enkephalin in rostral medullary raphe 5-HT neurons that is not reflected during wash. In both rostral and caudal medullary raphe cells, sEPSC amplitude did not change from baseline following met-enkephalin or wash (Figure 6B and D). These data indicate that presynaptic opioid receptors consistently attenuate glutamate release onto caudal medullary raphe 5-HT neurons.

**Figure 6.**
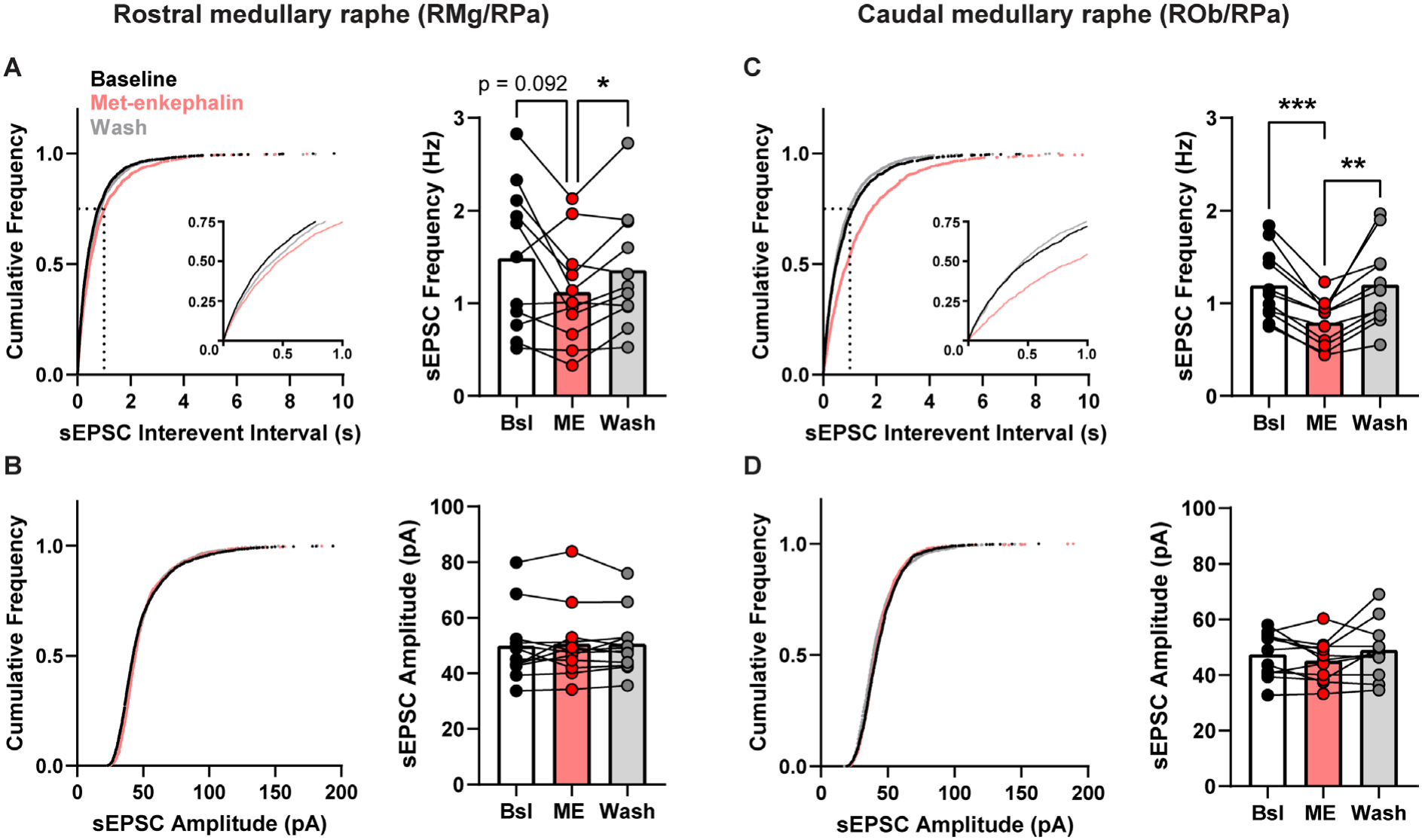
Presynaptic opioid receptors attenuate glutamate release onto caudal medullary raphe 5-HT neurons. Cumulative frequency distributions (left) and mean values (right) of spontaneous excitatory post synaptic current (sEPSC) **(A)** frequency and **(B)** amplitude at baseline (Bsl), met-enkephalin (ME, 3 µM), and Wash conditions from rostral medullary raphe tdT-labeled whole-cell voltage-clamp recordings in ePet-Cre/Ai14 mice (n=10, 7 RMg, 3 RPa). sEPSCs were pharmacologically isolated with picrotoxin (100 µM). ME did not significantly reduce sEPSC frequency or amplitude. Wash produced significantly greater sEPSC frequency compared to ME (repeated measures one-way ANOVA, Tukey’s post-hoc test, *p* = 0.0285). C and D, Cumulative frequency distributions and mean values of sEPSC **(C)** frequency and **(D)** amplitude from caudal medullary raphe tdT-labeled cells (n=11, 9 ROb, 2 RPa). ME reduced sEPSC frequency (repeated measures one-way ANOVA, Tukey’s post-hoc test, *p* = 0.0002) which was reversed by wash, no change in amplitude was detected. Each set of connected points represents an individual neuron. * *p* < 0.05, ** *p* < 0.01, *** *p* < 0.001.

Rostral medullary raphe 5-HT neurons also received significant inhibitory synaptic input (Figure 5). In contrast to mixed effects on excitatory transmission (Figure 6A), met-enkephalin robustly and consistently reduced sIPSC frequency (*p* = 0.0037) in rostral medullary raphe 5-HT neurons, which was reversed when met-enkephalin was washed from the slice (*p* = 0.0311, Figure 7A and B). sIPSC amplitude did not change from baseline following either met-enkephalin or wash (Figure 7C). Importantly, met-enkephalin decreased sIPSC frequency to a greater extent (32% ± 5.5 of baseline) than sEPSC frequency (81% ± 8.7 of baseline) (*p* = 0.0036, Figure 7D). Thereby suggesting that rostral medullary raphe 5-HT neurons are largely disinhibited by opioids through presynaptic opioid receptors; in agreement with prior work in which opioids attenuated electrically evoked inhibitory postsynaptic potentials in RMg presumed 5-HT neurons (Pan *et al*., 1990; Pan *et al*., 1993). Since caudal medullary raphe 5-HT neurons received limited inhibitory inputs (0.21 Hz ± 0.03), we were unable to establish a reliable sIPSC baseline frequency to investigate the presynaptic regulation of inhibitory neurotransmission by met-enkephalin. Despite this limitation, the lack of spontaneous inhibitory neurotransmission (Figure 5B) in conjunction with consistently attenuated glutamate release by met-enkephalin (Figure 6C) suggests that caudal medullary raphe 5-HT neurons are likely inhibited by opioids through presynaptic opioid receptors on excitatory inputs.

**Figure 7.**
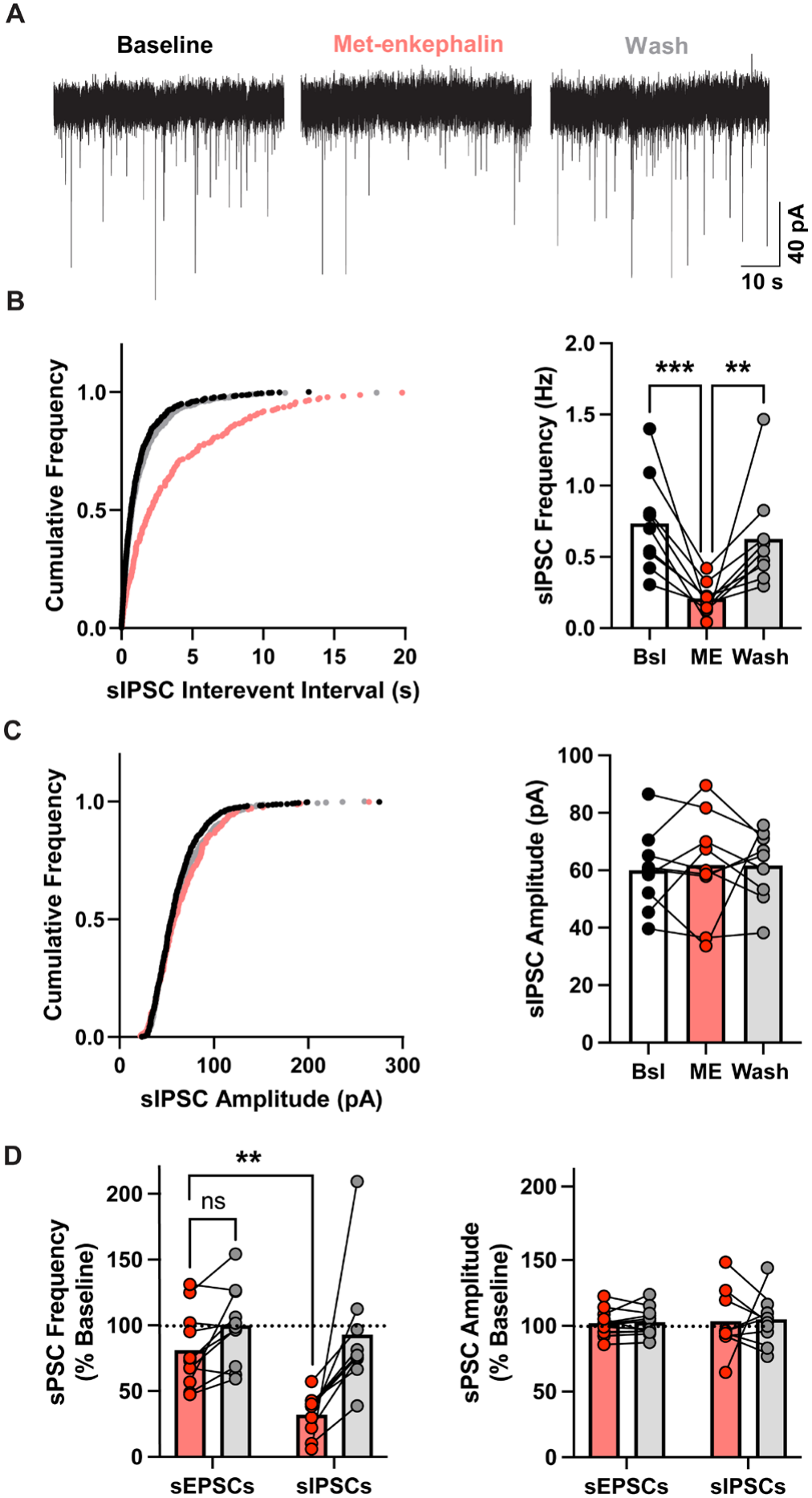
Presynaptic opioid receptors attenuate inhibitory neurotransmitter release onto rostral medullary raphe 5-HT neurons. **(A)** Representative whole-cell voltage-clamp recording of spontaneous inhibitory postsynaptic currents (sIPSCs) from a rostral medullary raphe tdT-labeled cell in an ePet-Cre/Ai14 mouse under Baseline (Bsl), Met-enkephalin (ME, 3 µM) and Wash conditions. DNQX (10 µM) was used to pharmacologically isolate sIPSCs under all conditions. Cumulative frequency distribution (left) and mean values (right) of **(B)** sIPSC frequency and **(C)** amplitude (n = 9 cells, 6 RMg, 3 RPa). ME decreased sIPSC frequency (Kruskill-Wallis, Dunn’s post-hoc test, *p* = 0.0008), which was reversed by wash. No change in amplitude was detected. **(D)** Comparisons between sEPSC (from Figure 5) and sIPSC frequency and amplitude in rostral medullary raphe tdT-labeled cells expressed as a percentage of baseline. ME reversibly reduced sIPSC frequency greater than sEPSC frequency (repeated measures two-way ANOVA, Bonferroni’s post-hoc test, *p* = 0.0036). Each set of connected points represents a single whole-cell recording. * *p* < 0.05, ** *p* < 0.01, *** *p* < 0.001.

### Presynaptic mu-opioid receptors on inputs to the medullary raphe regulate OIRD

Our results indicate that presynaptic opioid receptors on inputs to the medullary raphe regulate 5-HT neurons, although the physiological function of these receptors in OIRD remains to be elucidated. Since met-enkephalin, in addition to being a potent MOR agonist, is also a delta opioid receptor agonist, we sought to further verify that the aforementioned presynaptic effects were MOR mediated. To test this, we made whole-cell voltage-clamp recordings from tdT-labeled medullary raphe 5-HT neurons contained in brain slices and applied DAMGO (1 μM) following pharmacological isolation of sIPSCs in rostral medullary raphe cells, or sEPSCs in caudal medullary raphe cells. Similar to met-enkephalin, DAMGO attenuated the sIPSC frequency in rostral medullary raphe cells (*p* = 0.0029) which was reversed by naloxone (*p* = 0.0065, Figure 8A and B) without altering amplitude (Figure 8B). In caudal medullary raphe cells, DAMGO attenuated the sEPSC frequency (*p* = 0.0004) which was reversed by the MOR antagonist naloxone (1 μM) (*p* = 0.0042, Figure 9A and B). No significant change in amplitude was detected (Figure 9B). Importantly, DAMGO did not induce an outward hyperpolarizing current in any tdT-labeled medullary raphe cells (rostral (0/9), caudal (0/11)). These data indicate that presynaptic suppression of neurotransmitter release onto medullary raphe 5-HT neurons is mediated by MORs rather than the delta opioid receptor.

**Figure 8.**
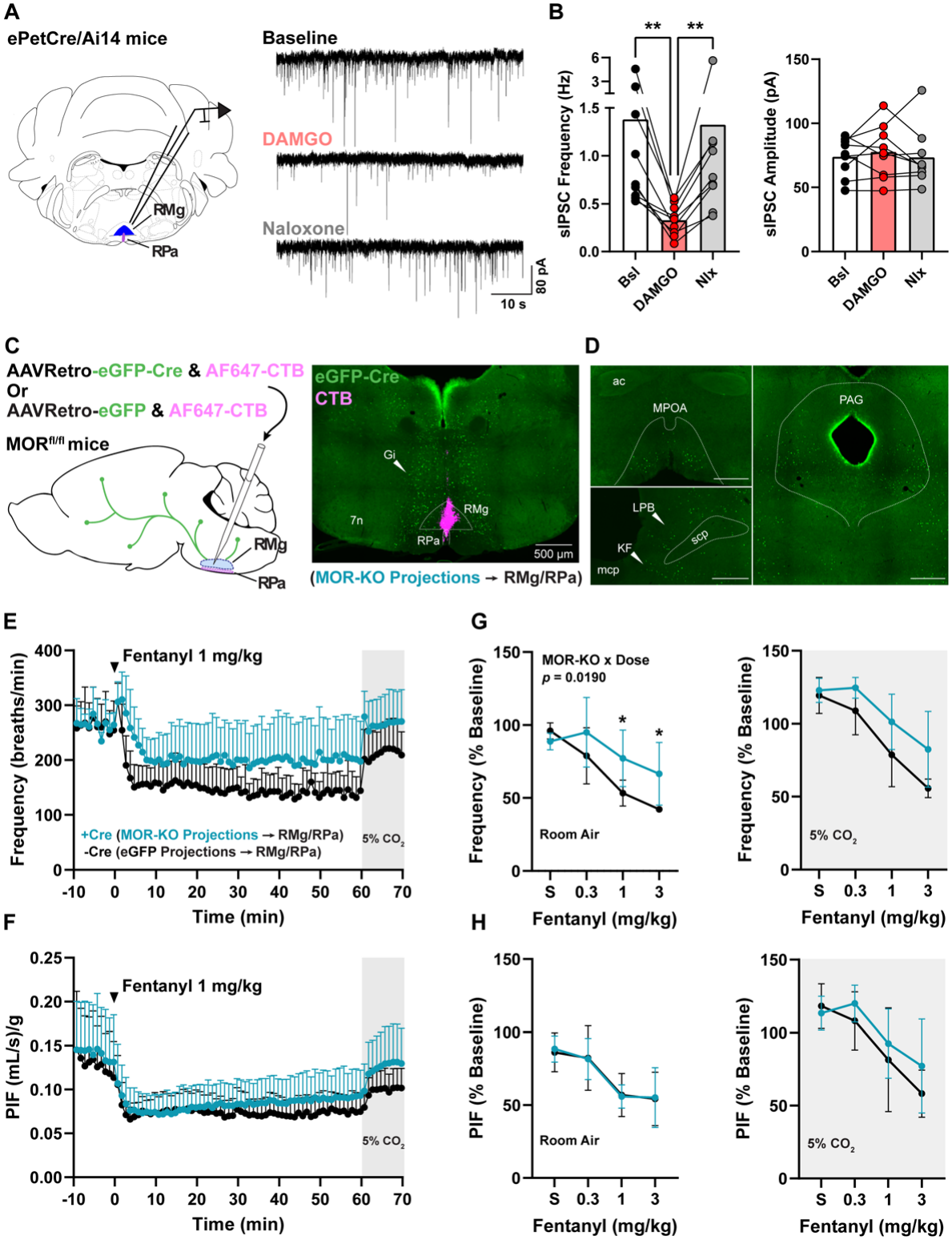
Presynaptic MORs in the rostral medullary raphe regulate respiratory rate under OIRD. **(A)** Representative whole-cell voltage-clamp recordings of spontaneous inhibitory postsynaptic currents (sIPSCs) from a rostral medullary raphe tdT-labeled cell of an ePet-Cre/Ai14 mouse under Baseline (Bsl), DAMGO (1 µM), and Naloxone (Nlx, 1 µM) conditions. DAMGO reduced the mean **(B)** sIPSC frequency (Kruskill-Wallis, Dunn’s post-hoc test, *p* = 0.0029) which was reversed by naloxone without altering amplitude (n = 9 cells, 7 RMg, 2 RPa). **(C)** Microinjection schematic and representative microinjections of retrograde AAV expressing eGFP-Cre (green) in MOR^flfl^ mice with AF647 cholera toxin B subunit to mark the injection site (magenta) in the rostral medullary raphe. **(D)** eGFP-Cre retrograde labeled cells in the medial preoptic area (MPOA), lateral parabrachial area (LPB), Kölliker-Fuse (KF), and periaqueductal gray (PAG). Scale bar = 500µm. **(E)** Breathing frequency and **(F)** peak inspiratory flow (PIF) at baseline and following injection of fentanyl (1 mg/kg, i.p.) (black triangle, t=0) plotted across time in room air and in 5% CO_2_ (shaded region). The turquoise traces indicate mice that received the eGFP-Cre expressing AAV (Cre+, n=6) and black traces, the eGFP expressing AAV (Cre-, n=5). Mean **(G)** breathing frequency and **(H)** PIF as a percentage of baseline (t=-10 to 0) in room air and hypercapnic conditions (shaded graphs) 5-20 minutes after injection of saline or fentanyl (0.3, 1.0, 3.0 mg/kg, i.p.). Two-way ANOVA of **(G)** breathing frequency revealed an interaction between MOR-KO and dose in room air (repeated measures, *F* (3,27) = 3.929, *p* = 0.0190). All data points are depicted as the mean ± SD, * *p* < 0.05. Aditional abbreviations include, anterior commissure (ac), facial nucleus (7n), gigantocellular reticular nucelus (Gi), middel cerebellar peduncle (mcp), raphe magnus (RMg), raphe pallidus (RPa), and superior cerebellar peduncle (scp).

**Figure 9.**
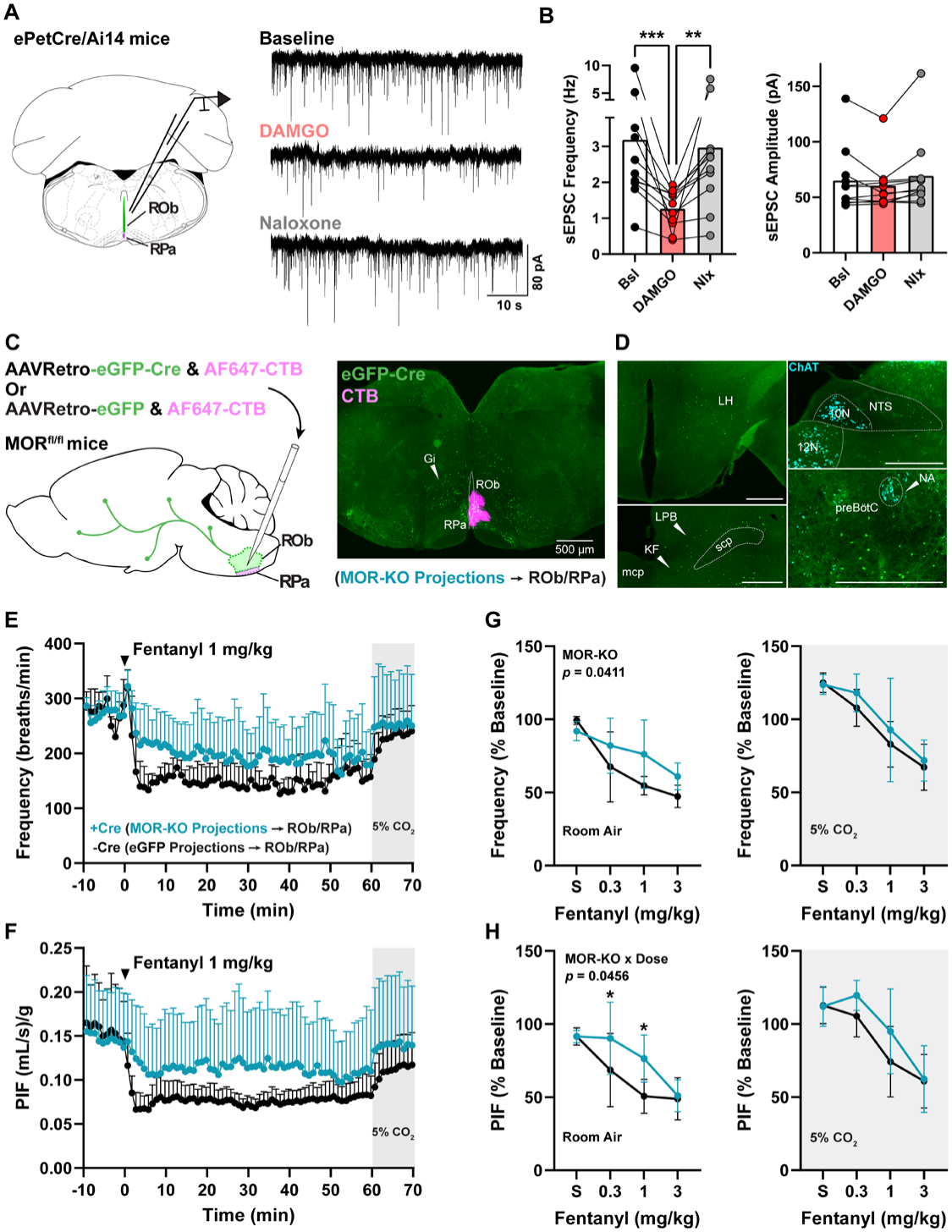
Presynaptic MORs in the caudal medullary raphe regulate respiratory rate and peak inspiratory flow under OIRD. **(A)** Representative whole-cell voltage-clamp recordings of spontaneous excitatory postsynaptic currents (sEPSCs) from a caudal medullary raphe tdT-labeled cell of an ePet-Cre/Ai14 mouse under Baseline (Bsl), DAMGO (1 µM), and Naloxone (Nlx, 1 µM) conditions. DAMGO reduced the mean **(B)** sEPSC frequency (Kruskill-Wallis, Dunn’s post-hoc test, *p* = 0.0004) which was reversed by naloxone without altering amplitude (n = 10 cells, 7 ROb, 3 RPa). **(C)** Microinjection schematic and representative microinjections of retrograde AAV expressing eGFP-Cre (green) in MOR^flfl^ mice with AF647 Cholera toxin B subunit to mark the injection site (magenta) in the caudal medullary raphe. **(D)** eGFP-Cre retrograde labeled cells in the lateral hypothalamus (LH), lateral parabrachial area (LPB), Kölliker-Fuse (KF) nucleus of the solitary tact (NTS), and preBötzinger complex (preBötC). Scale bar = 500µm. (**E)** Breathing frequency and **(F)** peak inspiratory flow (PIF) at baseline and following injection of fentanyl (1 mg/kg, i.p.) (black triangle, t=0) plotted across time in room air and in 5% CO_2_ (shaded region). The turquoise traces indicate mice that received the eGFP-Cre expressing AAV (Cre+, n=5) and black traces, the eGFP expressing AAV (Cre-, n=5). Mean **(G)** breathing frequency and **(H)** PIF as a percentage of baseline (t=-10 to 0) in room air and hypercapnic conditions (shaded graphs) 5-20 minutes after injection of saline or fentanyl (0.3, 1.0, 3.0 mg/kg, i.p.). Two-way ANOVA of **(G)** breathing frequency revealed a main effect of MOR-KO in room air (*F* (1,8) = 5.912, *p* = 0.0411). Two-way ANOVA of **(H)** PIF revealed an interaction between MOR-KO and dose in room air (repeated measures, *F* (3,24) = 3.102, *p* = 0.0456). All data points are depicted as the mean ± SD, * *p* < 0.05. Additional abbreviations include, dorsal motor nucleus of the vagus (10N), gigantocellular reticular nucelus (Gi), hypoglossal nucleus (12N), middle cerebellar peduncle (mcp),nucleus ambigous (NA) raphe obscurus (ROb), raphe pallidus (RPa), and superior cerebellar peduncle (scp).

To determine the function of presynaptic MORs in the medullary raphe to OIRD we conditionally deleted MORs from cells that innervate either the rostral or caudal medullary raphe in separate experiments. MOR^fl/fl^ mice were injected with retrograde AAV (AAVretro-hSyn-eGFP-Cre) into the rostral or caudal medullary raphe to express cre recombinase and delete MOR in cells that innervate the medullary raphe. As a control, MOR^flfl^ mice were injected with retrograde AAV encoding GFP (AAVretro-hSyn-eGFP). Injection of retrograde AAV into the caudal or rostral medullary raphe yielded eGFP-Cre labeled cells in multiple regions that express MORs (Wang *et al*., 2013; Zhao *et al*., 2020; Nguyen *et al*., 2023), some of which are involved in OIRD (Bachmutsky *et al*., 2020; Varga *et al*., 2020; Liu *et al*., 2021; Maletz *et al*., 2022; Arakawa *et al*., 2026). For rostral medullary raphe injections, eGFP-Cre labeled cells were observed across hypothalamic nuclei, with the densest labeling observed in the medial preoptic area of the rostral hypothalamus (Figure 8D) and sparser labeling caudally in the ventrolateral preoptic area (not shown). A notable quantity of eGFP-Cre labeled cells were also observed in the lateral parabrachial area, Kölliker-Fuse, periaqueductal gray (Figure 8D), and locus coeruleus (not shown). Caudal medullary raphe injection sites also yielded eGFP-Cre labeled cells across hypothalamic nuclei, including the lateral hypothalamus (Figure 9D). Sparse labeling was observed in the preBötzinger complex and the lateral and caudal divisions of the nucleus of the solitary tract (Figure 9D). Labeled cells were also observed in the lateral parabrachial area, Kölliker-Fuse (Figure 9D) and locus coeruleus (not shown), albeit, sparser than rostral medullary raphe injections.

We measured breathing in these mice using whole-body plethysmography in room air and under 5% CO_2_ following an injection of saline or three different doses of fentanyl (0.3, 1.0, and 3.0 mg/kg, i.p.) utilizing a within-subject design. Deletion of MORs from cells that innervate the rostral medullary raphe attenuated fentanyl-induced depression of respiratory rate at 1.0 (*p =* 0.0183) and 3.0 mg/kg (*p* = 0.0160) in room air (Figure 8E and G). Under hypercapnic conditions, the main effect of MOR knockout failed to reach statistical significance (*p* = 0.0558) and there was no interaction between MOR knockout and fentanyl dose (*p* = 0.1228, Figure 8E and G). MOR deletion did not influence fentanyl-induced depression of peak inspiratory flow in room air or hypercapnic conditions (Figure 8F and H). Deletion of MORs from cells that innervate the caudal medullary raphe attenuated fentanyl-induced depression of respiratory rate in room air (*p* = 0.0411) but not under hypercapnic conditions (Figure 9E and G). Fentanyl-induced depression of peak inspiratory flow was attenuated at 0.3 (*p* = 0.0404) and 1.0 mg/kg (*p* = 0.0155) but not at 3.0 mg/kg in room air nor at any fentanyl dose under hypercapnic conditions (Figure 9F and H). Thus, presynaptic MORs on inputs to medullary raphe 5-HT neurons may regulate OIRD through distinct suppression of inhibitory vs excitatory neurotransmission in the rostral and caudal medullary raphe, respectively.

## DISCUSSION

The medullary raphe has been implicated in OIRD through previously unknown mechanisms. Here we evaluated the contribution of MORs on 5-HT neurons and on inputs to the medullary raphe to OIRD and characterized the direct and indirect actions of opioids on medullary raphe 5-HT neurons in mice. Our results demonstrate that despite a portion of 5-HT neurons expressing *Oprm1*, medullary raphe 5-HT neurons largely were not hyperpolarized by MOR agonists, highlighting a potential deviation between MOR transcript and canonically functional protein expression. Rather, 5-HT neurons were distinctly regulated across the rostro-caudal axis of the medullary raphe by presynaptic MORs on inputs to 5-HT neurons that reduced neurotransmitter release. Rostral medullary raphe 5-HT neurons were disinhibited, while caudal medullary raphe 5-HT neurons were inhibited by presynaptic opioid receptors through suppression of GABA/glycine and glutamate release, respectively. Given that activation of the rostral medullary raphe can slow breathing and cause apnea (Verner *et al*., 2004), whereas caudal medullary raphe 5-HT neurons stimulate breathing (Depuy *et al*., 2011), the presynaptic opioid effects we identified in both of these regions would be detrimental to breathing. Indeed, we found that deletion of MORs from cells that project to either the rostral or caudal medullary raphe attenuated fentanyl-induced respiratory rate depression. Together, these results provide a mechanism by which presynaptic MORs on inputs to medullary raphe 5-HT neurons, rather than somatodendritic MORs on 5-HT neurons, contribute to OIRD.

### MORs on 5-HT neurons lacked physiological responses

We found that a portion of 5-HT neurons in the RMg, rostral RPa and LPGi express *Oprm1* at some point in development and in adulthood. In contrast, most 5-HT neurons in the ROb and caudal RPa do not express *Oprm1* in adulthood, despite them being labeled as having a history of *Oprm1* expression. Although it is unclear when or how this switch occurs, the observation warrants caution against reliance on genetic crosses with Cre driven reporter models to indicate relevant *Oprm1* expression in the caudal raphe in adulthood. The expression pattern of *Oprm1* we observed in adulthood is consistent with RNA sequencing showing 5-HT neurons in the RMg express *Oprm1* (Okaty *et al*., 2015), while 5-HT neurons in the caudal medullary raphe and more rostral regions of the raphe, like the dorsal raphe, possess very limited *Oprm1* (Okaty *et al*., 2015; Okaty *et al*., 2020; Castro *et al*., 2021). Furthermore, another study found *Oprm1* in the most caudal portions of the raphe (∼20% of cells, ROb and RPa), albeit whether these cells were serotonergic was not evaluated (Furdui *et al*., 2024). RNA sequencing also identified a small population of *Pet-1* 5-HT cells in the caudal DR (cluster 12) with high levels of *Oprm1* transcript (Okaty *et al*., 2020). While we did not examine this region in adult mice, we did observe these cells in slices from *Oprm1*-Cre/tdT mice.

Counter to our initial hypothesis, we found that deletion of MORs from 5-HT neurons yielded no effect on fentanyl-induced respiratory depression. This raises questions regarding the functional role of MORs on 5-HT neurons that are known to regulate breathing. Although *Pet-1* is expressed in virtually all 5-HT neurons (Hendricks *et al*., 1999; Scott *et al*., 2005), a minority of 5-HT neurons were unlabeled with tdT in ePet-Cre/Ai14 mice and some Tph2+ cells of ePet-Cre/MOR^fl/fl^ mice retained some *Oprm1* expression. While there was significant deletion of *Oprm1*, we cannot rule out that a complete loss of *Oprm1* expression in all 5-HT neurons may yield a different result. The finding that the vast majority of medullary raphe 5-HT neurons were not hyperpolarized by either met-enkephalin or DAMGO (rostral (2/45), caudal (0/30)) is another likely explanation for why deletion of MORs from 5-HT neurons did not change fentanyl-induced respiratory depression. The literature is mixed: some studies also found that presumed RMg 5-HT neurons in rat and guinea pig were not hyperpolarized by MOR agonist (Pan *et al*., 1990; Pan *et al*., 1993). Another study found that RMg 5-HT neurons from mouse pups (P7-22) were hyperpolarized by MOR agonist (Pedersen *et al*., 2011), suggesting there could be age-dependent regulation of canonical somatodendritic MOR function.

The lack of hyperpolarization we observed in caudal medullary raphe 5-HT neurons is consistent with a lack of *Oprm1* transcript in adulthood. However, the inability of MOR agonists to hyperpolarize rostral medullary raphe 5-HT neurons does not match. Approximately a third (38%) of rostral medullary raphe 5-HT neurons express *Oprm1* transcript, but only 2 out of 45 rostral medullary raphe 5-HT neurons we recorded from were hyperpolarized by MOR agonists. It is unclear if this difference is due to lack of translation to functional protein, a consequence of receptor localization, or sampling bias since we recorded from tdT-labeled Pet-1 lineage 5-HT neurons. We think it is unlikely due to sampling bias since we recorded from a significant number of RMg 5-HT neurons and prior studies that identified serotonergic neurons based on electrophysiological properties and post-hoc immunocytochemistry, rather than genetic labeling, also did not observe MOR-mediated hyperpolarization of RMg 5-HT neurons (Pan *et al*., 1990; Pan *et al*., 1993). However, we did not directly identify levels of *Oprm1* transcript in 5-HT neurons that were recorded from post-hoc. Thus, we cannot directly determine the proportion of medullary raphe 5-HT neurons that contained *Oprm1* transcript yet failed to hyperpolarize in the presence of met-enkephalin or DAMGO. Selective trafficking of MORs from the somatodendritic compartment to the axon terminals could prevent MORs from interacting with GIRK at the soma, which is necessary for hyperpolarization. Presynaptic localization of MORs would presumably serve to attenuate neurotransmitter release (Bateman & Levitt, 2023), which would have diverse physiological consequences specific to the circuit. Indeed, pharmacological and genetic manipulations have been shown to skew GPCR localization away from somatodendritic compartments. For example, brain slices incubated with forskolin exhibited increased MOR insertion into GABAergic terminals in a cAMP-PKA pathway dependent manner (Browning *et al*., 2004). Moreover, mice deficient in acetylcholine esterase exhibited increased localization of the M2 muscarinic receptor to axonal varicosities which coincided with reduced localization to the cell membrane in the somatodentritic compartment (Decossas *et al*., 2003). Serotonin neurons have the ability to sort Gi/o-coupled receptors, since 5-HT1A receptors are located on the somatodendritic compartment, but 5-HT1B/D receptors are located on axon terminals of 5-HT neurons (Sari *et al*., 1999; Morikawa *et al*., 2000; Levitt *et al*., 2013). Such selective targeting of GPCRs to axon terminals has been proposed to address discrepancies between receptor transcript expression and a lack of functional receptor activity or ligand binding (Mansour *et al*., 1995; Le Merrer *et al*., 2009). Nonetheless, we are not aware of any studies that have functionally demonstrated this discrepancy in a circuit without blunt pharmacological or genetic manipulations to skew MOR localization.

### Presynaptic opioid receptors have opposing effects on rostral vs. caudal medullary raphe 5-HT neurons

The near absence of somatodendritic opioid receptors in medullary raphe 5-HT neurons we recorded from prompted us to investigate presynaptic opioid receptor function on inputs to 5-HT neurons. We found that met-enkephalin preferentially reduced inhibitory neurotransmitter release onto rostral medullary raphe 5-HT neurons. DAMGO, a MOR selective agonist, also attenuated inhibitory neurotransmitter release onto rostral medullary raphe 5-HT neurons. This finding is consistent with a prior study which demonstrated that electrically evoked inhibitory postsynaptic potentials were attenuated by met-enkephalin and DAMGO, but not DPDPE, a delta opioid receptor (DOR) agonist, in a population of RMg cells coined “primary cells” (Pan *et al*., 1990). The identity of this population of cells was later found to be serotonergic (Pan *et al*., 1993). Thereby suggesting that presynaptic opioid receptor activation leads to disinhibition of rostral medullary raphe 5-HT neurons, thus increasing excitability. Conversely, we found that met-enkephalin and DAMGO attenuated spontaneous glutamate release onto caudal medullary raphe 5-HT neurons, suggesting they are inhibited by opioids through presynaptic opioid receptors. The opposing actions of opioids on rostral and caudal medullary raphe 5-HT neurons accentuates the distinct physiological roles of these raphe cell populations as both outcomes could negatively influence breathing.

### Role of presynaptic opioid receptors in the medullary raphe on breathing

Considerable evidence demonstrates that 5-HT neurons in the medullary raphe are implicated in OIRD. Microinjection of DAMGO into the caudal medullary raphe of anesthetized rats reduces minute ventilation through decreases in tidal volume (Zhang *et al*., 2007, 2009), and MOR antagonist in the caudal medullary raphe reverses OIRD induced by systemic opioid (Palkovic *et al*., 2022). Therefore, MORs in the caudal medullary raphe are likely integral to OIRD. Given that met-enkephalin and DAMGO failed to hyperpolarize, but rather suppressed glutamate release onto caudal medullary raphe 5-HT neurons, it’s likely that presynaptic MORs in the caudal medullary raphe are responsible for DAMGO-induced respiratory depression. In support of this, we found that deletion of MORs from cells that innervate the caudal medullary raphe attenuated fentanyl-induced depression of respiratory rate and peak inspiratory flow. Further supporting the notion that ROb 5-HT neurons provide excitatory drive to the respiratory network (Ptak *et al*., 2009; Depuy *et al*., 2011), and that presynaptic MORs may serve as a regulatory element to suppress this drive. Furthermore, endogenous tone at MORs in the caudal medullary raphe has been shown to regulate breathing. Microinjection of CTAP into the caudal medullary raphe of adult vagotomized and decerebrate rabbits increased breathing rate and phrenic nerve activity (Palkovic *et al*., 2022). The culmination of these findings suggest that activation of presynaptic MORs suppress caudal medullary raphe 5-HT neuron activity and subsequent excitatory drive to the respiratory network.

Based on prior studies the role of the rostral medullary raphe in OIRD is less clear. In one study, DAMGO injection into the rostral medullary raphe (approximately RMg) of anesthetized rats did not change minute ventilation in normocapnic or hypercapnic conditions (Zhang *et al*., 2007). However, a later study yielded conflicting results whereby microinjection of DAMGO into the rostral ventromedial medulla (which overlaps RMg and RPa) of lightly anesthetized rats depressed breathing and produced analgesia (Phillips *et al*., 2012). It’s possible that discrepancies may arise due to the type of anesthetic used, its extent, and gas mixture supplied under anesthesia. In our study in awake mice, we found that deletion of MORs from cells that innervate the rostral medullary raphe attenuated fentanyl-induced depression of respiratory rate. Thus, presynaptic MORs on inputs to the rostral medullary raphe may contribute to the respiratory depressing effects of DAMGO microinjection into the rostral ventromedial medulla (Phillips *et al*., 2012). Unlike knockout of MORs from cells that innervate the caudal medullary raphe, there was no effect on peak inspiratory flow depressed by fentanyl in mice with MORs deleted from inputs to the rostral medullary raphe. The differential role of presynaptic MORs on inputs to the caudal and rostral medullary raphe in regulating peak inspiratory flow under OIRD may relate to the distinct projection targets of the 5-HT neurons. 5-HT neurons in the caudal medullary raphe innervate multiple respiratory motor nuclei that are responsible for maintaining airway patency (trigeminal nucleus, facial nucelus, nucleus ambiguous, spinal accessory nucleus, and hypoglossal nucleus) and diaphragm activity (phrenic motor nucleus) (Depuy *et al*., 2011; Hennessy *et al*., 2017). Projections to the respiratory rhythm generating preBötzinger complex (Depuy *et al*., 2011; Hennessy *et al*., 2017) and its functional regulation by caudal medullary raphe 5-HT have also been described (Ptak *et al*., 2009). Conversely, 5-HT neurons in the rostral medullary raphe lack innervation of motor nuclei, rather projecting to regions involved in chemosensory processing and respiratory rate regulation (locus coeruleus, parabrachial nucleus, retrotrapezoid nucleus, nucleus of the solitary tract and preBötzinger complex) in addition to the dorsal horn of the spinal cord (Brust *et al*., 2014). Despite rostral medullary raphe 5-HT neurons responding to low pH (Brust *et al*., 2014; Mouradian *et al*., 2022) and possessing widespread projections to chemosensory regions, we did not observe a significant effect of MOR deletion from cells that innervate the rostral medullary raphe on fentanyl-induced respiratory depression under hypercapnia.

Rostral ventromedial medullary neurons can be categorized into three predominant functional groups: “on”, “off”, or neutral cells depending on their response to noxious stimuli. “On cells” facilitate nociception, and their firing rate is suppressed by MOR agonists. In opposition, “off cells” attenuate nociception, and their firing rate is increased by MOR agonists through disinhibition (Heinricher & Tortorici, 1994; Listos *et al*., 2019). Lastly, neutral cells have not demonstrated a clear anti- or pro-nociceptive role and are not modulated by MOR agonists (Heinricher *et al*., 1992; Hryciw *et al*., 2021). Interestingly one study has suggested that “on cells”, in the rostral ventromedial medulla were primarily responsible for the respiratory depressing effects of DAMGO, while “off cells” were primarily responsible for the analgesic effects (Phillips *et al*., 2012). Our slice recordings and others indicate that 5-HT neurons in the rostral medullary raphe are disinhibited by opioids in a similar manner to “off cells”, suggesting that they may regulate nociception (Pan *et al*., 1993). Despite this, previous work has demonstrated that 5-HT neurons in the rostral ventromedial medulla should not be considered on, off, or neutral cells, due to functionally distinct discharge patterns of excitation or inhibition in response to noxious stimuli (Gao & Mason, 2000), which reflects the potential heterogeneity of 5-HT neurons and their physiological function in this region. Although 5-HT in the rostral ventromedial medulla is known to regulate the descending control of pain, determining its precise anti- or pronociceptive role has yielded conflicting results and may differ by distinct populations of 5-HT neurons (Suzuki *et al*., 2004; Cai *et al*., 2014; Heijmans *et al*., 2021; Ganley *et al*., 2023). Thus, translating our finding that presynaptic opioid receptors disinhibit rostral medullary raphe 5-HT neurons to a distinct role in nociception remains challenging and is likely context dependent.

### Opioid sensitive inputs to medullary raphe 5-HT neurons

We found that 5-HT neurons in the medullary raphe are regulated by presynaptic MORs, but the identity of these opioid sensitive inputs remains elusive. The unusual finding that caudal medullary raphe 5-HT neurons receive starkly limited inhibitory neurotransmission that decreases as a function of distance from bregma suggests 5-HT neurons are innervated by distinct cell populations along the rostro-caudal axis. Due to limited fast synaptic inhibitory neurotransmission, caudal medullary raphe 5-HT neurons may rely on autoinhibition or collaterals from other 5-HT neurons to prevent overexcitation through 5-HT release. Indeed, elevating extracellular 5-HT or application of 5-HT1A agonist inhibits 5-HT neuron firing (Aghajanian *et al*., 1970; Wang & Aghajanian, 1978; Pan *et al*., 1993). Excitatory opioid sensitive inputs to caudal medullary raphe 5-HT neurons could arise from the inspiratory rhythm generating preBötzinger complex, as reciprocal connections between the two have been described (Ptak *et al*., 2009), in agreement with retrograde labeling we observed. Moreover, MORs are expressed in excitatory preBötzinger complex neurons that are involved in OIRD (Bachmutsky *et al*., 2020; Baertsch *et al*., 2021; Bateman & Levitt, 2023). Retrograde labeled cells were also observed in the lateral hypothalamus. ROb/RPa cells express the orexin 1 receptor (Marcus *et al*., 2001) and are proximal to orexin-A immunoreactive fibers (Berthoud *et al*., 2005). Thus, opioid sensitive excitatory projections to the caudal medullary raphe may also arise from orexigenic neurons of the lateral hypothalamus. Importantly, orexin neurons in the lateral hypothalamus abundantly express machinery for glutamate release (Mickelsen *et al*., 2017), with approximately half expressing MORs (Georgescu *et al*., 2003). Retrograde labeled cells were also noted in the nucleus of the solitary tract, lateral parabrachial area, and Kölliker-Fuse, which express MORs, and are involved in OIRD (Levitt *et al*., 2015; Varga *et al*., 2020; Liu *et al*., 2021; Maletz *et al*., 2022). These nuclei may serve as a further source of opioid sensitive excitatory inputs to caudal medullary raphe 5-HT neurons as a substantial population of cells in these nuclei have been found to co-express *Oprm1* and *Vglut2* (Furdui *et al*., 2024).

We observed retrograde labeling from rostral medullary raphe microinjection sites across hypothalamic regions, notably in the preoptic area. Specifically, GABAergic neurons in the preoptic area of the rostral hypothalamus project to, and inhibit, sympathetic premotor neurons in the rostral medullary raphe (Nakamura *et al*., 2002; Tanaka *et al*., 2002; Conceição *et al*., 2019). Since ventrolateral preoptic area cells are hyperpolarized by morphine and express MORs (Wang *et al*., 2013), it’s possible that these inputs contribute to MOR-mediated disinhibition of rostral medullary raphe 5-HT neurons. The medial preoptic area, in which the densest retrograde labeling across the preoptic area was observed, is also known to express MORs (Zhao *et al*., 2020). Dense retrograde labeling was also observed in the periaqueductal gray, in agreement with prior studies (Hermann *et al*., 1997). One study further determined that the vast majority of *Oprm1*-expressing periaqueductal cells that innervate the rostroventromedial medulla (approximately rostral medullary raphe) are excitatory (96.6%) rather than inhibitory (3.3%) (Nguyen *et al*., 2023). Thus, it’s unlikely that the periaqueductal gray is responsible for the MOR-mediated disinhibition of rostral medullary raphe 5-HT neurons that we observed. Other possible nuclei expressing MORs in which retrograde labeling was observed and are known to innervate the rostral medullary raphe include the lateral parabrachial area, Kölliker-Fuse, and locus coeruleus (Hermann *et al*., 1997). Nonetheless, the functional significance of inputs to the medullary raphe from individual neuronal populations remains to be tested.

Together, our results demonstrate that medullary raphe 5-HT neurons are distinctly regulated by presynaptic MORs on inputs along the rostro-caudal axis, and MORs on inputs to both the rostral and caudal medullary raphe contribute to OIRD. Future work determining the function of specific inputs to 5-HT neurons in breathing control will provide insight into the mechanisms of OIRD and the viability of serotonergic agents for treating OIRD.

## METHODS

### Animals and Ethical Approval

All experiments were conducted in accordance with the National Institutes of Health guidelines and approved by the Institutional Animal Care and Use Committee at the University of Michigan. Adult mice (male and female, 2-5 months old) were utilized for experiments. Mice were housed on a 12-hour light-dark cycle with food and water ad libitum. ePet-Cre mice (Jackson Labs Stock #012712) were bred with Ai14 mice (Jackson Labs Stock #007914) and Oprm1^fl/fl^ mice (Jackson Labs Stock #030074) to generate ePet-Cre/Ai14 and ePet-Cre/Oprm1^fl/fl^ mice, respectively. Oprm1^Cre/+^ (Jackson Labs Stock #035574) were bred with Ai14 mice (Jackson Labs Stock #007914) to generate Oprm1^Cre/+^/Ai14 mice. Data from 106 mice are included in this study: 62 for slice recordings, 35 for whole-body plethysmography, three for immunohistochemistry, and six for fluorescent in situ hybridization.

### Drugs

Fentanyl was obtained from the NIDA Drug Supply Program. [Met^5^]-enkephalin acetate salt, DAMGO, bestatin, DL-thiorphan, picrotoxin, DNQX, and MK801 were purchased from Sigma-Aldrich (St Louis, MO). 8-OH-DPAT and WAY-100635 were purchased from Tocris Bio-Techne (Minneapolis, MN). Bestatin (10 µM) and DL-thiorphan (1 µM) were combined with [Met^5^]-enkephalin to prevent its degradation. All drugs were applied to slices by bath perfusion.

### Immunohistochemistry

Adult Oprm1^Cre/+^/Ai14 and MOR^fl/fl^ mice were anesthetized with isoflurane and transcardially perfused with 4°C chilled PBS (0.01M) followed by 10% neutral buffered formalin. The brains were extracted and stored at 4°C in 10% neutral buffered formalin for approximately 12 hours then transferred to 30% sucrose in PBS (0.01M) for cryoprotection. Coronal brain sections (50 µm) for free-floating immunohistochemistry were prepared using a cryostat. Free-floating brain slices were washed with PBS-T (PBS and 0.3% Triton-X-100) over three five-minute washes and incubated with blocking buffer (PBS, 3% Normal Donkey Serum, 0.3% Triton-X-100, and 2% Bovine Serum Albumin) for one hour. Primary antibodies for Oprm1^Cre/+^/Ai14 mouse tissue (Goat anti-Tph2; Cat# ab121013, Abcam, 1:1000), and MOR^flfl^ mouse tissue (Rabbit anti-GFP AF488 conjugate; Cat# A21311, Invitrogen, 1:1000), and (goat anti-ChAT; Cat# AB114P, Millipore Sigma, 1:1000) were diluted in the blocking buffer and incubated with slices overnight at 4°C. Sections were washed with PBS (0.01M) and incubated with secondary donkey anti-goat Alexa 647 antibody (Cat# A-21447; ThermoFisher Scientific, 1:400) in dilution buffer (PBS, 0.3% Triton-X-100, 1% Bovine Serum Albumin) for one hour at room temperature. Sections were washed with PBS 0.01M and incubated with DAPI (Cat# H3570; ThermoFisher Scientific, 1:5000) diluted in PBS for one-minute. Images were collected on a Zeiss LSM 880 confocal microscope and processed post-hoc in FIJI.

### RNAScope

Adult mice (MOR^fl/fl^, and ePetCre-MOR^fl/fl^) were decapitated and their brains were snap frozen in dry ice-chilled isopentane before storage at -80°C for at least 24 hours before sectioning. Coronal brain sections 15 μm thick were sliced using a cryostat and mounted to Superfrost Plus slides (Fisher) and then stored at -80°C prior to performing fluorescent in situ hybridization. The assay was carried out in accordance with the RNAScope Multiplex Fluorescent V2 Assay instructions for fresh frozen tissue (Advanced Cell Diagnostics). Sections were briefly fixed in 4°C chilled 10% neutral buffered formalin and dehydrated in 50%, 70%, and 100% ethanol solutions prior to protease IV treatment. Probes acquired from Advanced Cell Diagnostics for *Tph2* (Cat# 318691) and *Oprm1* (Cat# 315841) or 2-plex negative control probe (Cat# 320751) were then hybridized to the tissue. Following a series of signal amplification steps brain slices were incubated with fluorescent Opal 520 (1:1000) and Opal 570 (1:1000) dyes (Akoya Biosciences) for channels 1 and 2, respectively. DAPI was then briefly applied to each slice. Coverslips were mounted with Fluoromount-G mounting media (Fisher). Images were collected on a Zeiss LSM 880 confocal microscope and processed post-hoc in FIJI. 2-plex negative control probe treated tissue was used to obtain proper LUT values that resulted in blank signal for subsequent image analysis. 5-HT neurons were identified by *Tph2* signal that was colocalized to DAPI. This signal was robust such that it did not appear as typical punctate signal. *Oprm1* expressing 5-HT neurons were identified by the presence of at least four *Oprm1* puncta colocalized to *Tph2* signal and proximal to DAPI. The *Oprm1* signal was also only considered valid in 5-HT neurons when the distribution of puncta conformed to the *Tph2* signal.

### Whole body plethysmography

Adult male and female ePetCre-MOR^fl/fl^ mice their Cre-negative littermates, and MOR ^fl/fl^ mice that underwent stereotaxic surgery were habituated to whole-body plethysmography chambers (Emka technologies) across two one-hour sessions. Chambers were ventilated with a constant flow (0.6 L/min) of compressed room air or hypercapnic air (5% CO2, 21% O2, balance nitrogen). To calibrate plethysmography chambers, the humidity and temperature of the chambers were recorded followed by injection of air (10 mL/ 5 s). Body surface temperature was measured by using an infrared thermometer directed at the mid-sternal surface of the chest. On experimental days, using a within subject design, mice received a single intraperitoneal injection of saline, 0.3, 1.0, or 3.0 mg/kg fentanyl after a 10-minute baseline collection period. Each experiment took place at least one week after the-prior experiment to mitigate tolerance to the respiratory depressing effects of fentanyl. Data were acquired at 1000 Hz, smoothed by a factor of 5 and analyzed using IOX2 software (Emka technologies). Events were rejected if the peak-to-peak ratio failed to reach 1.0 ml/s or if the ratio of inspiratory volume to expiratory volume was below 80%. Breathing parameters including breathing rate (BPM), tidal volume (TV), and peak inspiratory flow (PIF) were continuously collected using IOX (Emka Technologies) for 60 minutes in room air following injection of saline or fentanyl and 10 minutes under hypercapnic conditions (5% CO_2_). BPM was computed as the sum of inspiratory and expiratory time. PIF was defined as the maximum inspiratory flow during a single breath and was normalized to body weight. Data were binned in 1-minute intervals.

### Brain slice electrophysiology

Adult male and female ePetCre-Ai14 mice (2-5 months old) were anesthetized with isoflurane and decapitated. The brain was extracted, and slices (230 μm thick) were made containing the medullary raphe using a vibratome (VT 1200S, Leica Biosystems,) in warmed and oxygenated artificial cerebrospinal fluid (aCSF) that contained the following (in mM): 126 NaCl, 2.5 KCl, 1.2 MgCl2, 2.4 CaCl2, 1.2 NaH2PO4, 11 d-glucose, and 21.4 NaHCO3. MK-801 (10 μM) was added to the cutting solution to protect against NMDAR-mediated excitotoxicity. Slices were stored at 33°C in aCSF and allowed to equilibrate for at least 30 minutes before recording. Brain slices were transferred to the recording chamber and perfused with warmed and oxygenated (95% O_2,_ 5% CO_2_) aCSF 33-35°C.

Slices and cells were visualized using an upright microscope (Nikon FN1) equipped with a Basler acA3088-57um camera. Anterior posterior coordinates along the medullary raphe rostro-caudal axis were identified using landmarks such as the shape of the 4^th^ ventricle and inferior olives in conjunction with the mouse brain atlas (Paxinos and Franklin, 2008). TdTomato containing cells were identified using LED epifluorescence and a Texas Red filter cube (ex 559 nm/ em 630 nm). Recordings were made using a Multiclamp 700B amplifier and Digidata 1440A digitizer (Molecular Devices) in voltage clamp mode (Vhold -60 mV) from tdTomato containing neurons along the rostro-caudal axis of the medullary raphe (-5.2 to -7.4). Borosilicate glass thin-walled pipettes were pulled to 2-5 MΩ and filled with internal solution containing the following (in mM) 57.5 potassium methanesulfonate, 57.5 KCl, 20 NaCl, 1.5 MgCl_2_, 5 HEPES, 2 BAPTA, 2 Mg-ATP, 0.2 Na-GTP. Data were collected at 20kHz with pCLAMP 10.7 (Molecular Devices) or at 400 Hz with PowerLab (LabChart 8.13, AD insturments) to monitor changes in the holding current. Spontaneous postsynaptic currents (sPSCs) were analyzed starting two minutes after drug application. Met-enkephalin and 8-OH-DPAT mediated GIRK currents were confirmed through reversible increases in the holding current exceeding 10pA/min in conjunction with increased conductance that reversed direction near the equilibrium potential of potassium (-90 mV) during successive -10mV steps (-50mV to -140mV). Series resistance was calculated intermittently by applying -5mV hyperpolarizing steps and remained <20MΩ for inclusion.

### Stereotaxic surgery

Adult male and female MOR^fl/fl^ mice were anesthetized with 4% isoflurane prior to maintenance with 2% isoflurane and placement in a stereotaxic alignment system (Kopf Instruments model 1900, Tujunga, CA). An incision across the scalp was made to expose the skull. Bregma and lambda were located and the angle of the head was positioned such that bregma and lambda were level along the anteroposterior (y) axis, and for the lateral surfaces of the skull, the mediolateral (x) axis. A craniotomy was performed targeting either the caudal medullary raphe (y=-1.9mm from lambda, x=0.0mm from bregma, z= -5.4 → -5.1) or the rostral medullary raphe (y=-0.6mm from lambda, x=0.0mm from bregma, z=-5.3). Virus (AAVretro.hSyn.HI.eGFP-Cre.WPRE.SV40 1.3×10^13^ vg/mL, or AAVretro-hSyn-EGFP 1.7×10^13^ vg/mL, Addgene) was combined 1/1 with cholera toxin subunit b, Alexa fluorophore 647 conjugate (Cat#C34778; Invitrogen) and loaded into glass pulled micropipettes and injected with a Nanoject III pressure injector (Drummond Scientific Company) at a rate of 10 nl every 20s with a total volume of 100 nL. Since the caudal medullary raphe spans across the dorsoventral axis, 50 nl was injected ventral (-5.4) prior to an additional 50 nL injection more dorsal (-5.1). Following each injection, the pipette was left in place for 10 mins before being slowly retracted from the brain. Animals were given carprofen (5.0mg/kg in saline, s.c.) and the scalp wound was closed with Vetbond tissue adhesive (3M Animal Care Products). Mice were used for whole body plethysmography experiments starting 4-weeks later.

### Statistical analysis

All statistical analyses were performed with GraphPad Prism 10. To determine whether non-parametric or parametric statistical testing were appropriate for a given dataset the D’Agostino-Pearson omnibus normality test was conducted. For normally distributed data, comparisons across a single independent variable with three levels were made repeated measures analysis of variance (ANOVA) followed by Tukey’s post-hoc test. Repeated measures two-way ANOVA with Bonferroni post-hoc test were used for comparisons across two independent variables with two levels, and Tukey’s post-hoc test for comparisons with four levels. Pearson correlation coefficient was used to test the linear correlation between two variables. Student’s t-test (two-tailed) was used for comparisons between a single independent variable with two levels if the datasets indicated equal variances. Data that were non-equally distributed were compared with the Kruskal-Wallis test followed by Dunn’s post hoc test. Alpha level was set to < 0.05 for all statistical tests. Standard deviation was used for error bars in all figures.

## Acknowledgements

Supported by R01 DA061320. RCP was supported by T32 DA007281 and F31DA066153.

## Author Contributions

Conceptualization and Funding Acquisition (ESL), Methodology (RCP, KA, JRWF), Data Analysis (RCP, KA, JRWF), Writing – original draft (RCP), Writing – review & editing (RCP, KA, JRWF, ESL)

